# Retained paralogs have both conserved and divergent functional contexts across post-embryonic development in teleosts

**DOI:** 10.64898/2026.12.29.777278

**Authors:** Agneesh Barua

## Abstract

Many teleost fish undergo extensive ecological, physiological, and morphological changes during post-embryonic development, offering a unique and relatively unexplored opportunity to study how retained duplicates function. Here, I investigate expression dynamics of duplicates across post-embryonic development in three teleost species. I find that in most duplicate pairs; one copy typically dominates in expression level across post-embryonic development. Using gene expression trajectories and gene co-expression networks, I show that paralog pairs are far more similar in their developmental timing and network context than unrelated genes. Among pairs with similar trajectories, almost half work in different network contexts. Pairs that share both trajectories and network context were highly tissue specific, typically restricted to the nervous system and eye. This pattern persisted even after accounting for tissue composition. In contrast, pairs with divergent contexts were more broadly expressed and were involved in metabolic, cytoskeletal, and immune functions. Some divergent pairs exhibited a switch-like pattern where they exchanged dominance across the developmental transition, in close proximity to thyroid hormone peaks, likely in response to changes in ecological demands. Dating the duplicates showed that younger pairs tend to have more similar trajectories and network context as compared to older genes. Duplicates originating from the teleost whole genome duplication were on average more similar in both contexts as compared to small-scale duplicates of the same age. The diverse functional contexts of paralog pairs suggests that retention may occur through different combinations of dosage requirements, overlapping contributions, ecological importance, and functional specialisation, rather than one single mechanism.

## Introduction

To understand how genomes evolve it is essential to understand the history and fate of gene duplicates. Although gene duplication is a major source of evolutionary raw material, it was initially believed that the most common fate of duplicates is loss (1). However, the observed proportion of duplicates in genomes suggests that there are biological mechanisms that retain and preserve duplicates well beyond initial expectations (2). As a result, multiple models have been proposed to try and explain how duplicates are retained (3, 4). Central to all these models is the idea of some kind of functional modification of gene copies, be it one copy acquiring new functions through neofunctionalisation (1), partitioning of ancestral functions between copies via subfunctionalisation (2), or an enhancement of gene functioning through dosage amplification of its protein product (5, 6). Therefore, to explain how and why gene duplicates are retained we need to distinguish the multiple ways gene duplicates function, and the subtle, or not so subtle ways in which the individual copies can vary in their functions.

Gene expression is routinely used to assess gene function (7, 8). The tissue, cell type, developmental stage, and environmental conditions in which a gene is expressed (i.e. transcribed) can be considered the *expression domain* in which the gene functions. While there are obvious nuances that underlie its relationship to a phenotype (8), studies of gene expression have uncovered the genetic underpinnings behind the evolution of cell types (9), tissue systems (10, 11), and complex traits (12, 13). Gene expression is also particularly useful when trying to distinguish functional differences between gene duplicates, especially recent paralogs (14, 15). That being said, much of our understanding of duplicates’ gene expression comes from comparisons across individual tissues and organs (16–18), or analysis of embryonic development (19, 20).

The functioning of genes during embryogenesis is essential in laying out the major body plan of the animal. However, organisms continue developing long after embryogenesis and can undergo extensive post-embryonic developmental remodelling, perhaps best illustrated by metamorphosis. Metamorphosis is a pivotal life-history transition during which many of the adult traits that influence survival and reproductive success are formed (21). Therefore, changes in gene function during this period can affect adult phenotypes and influence their evolutionary trajectories. Yet, how gene duplicates function during this post-embryonic transition, and how their roles relate to their evolutionary retention and divergence, remains relatively underexplored.

In this study I investigate how gene duplicates function across post-embryonic development in three species of teleost fish that diverged around 200 million years ago. I characterise the functional context of the duplicates using a combination of gene expression trajectory, which captures temporal coordination between gene copies, and co-expression networks, which places each copy within a broader regulatory architecture of coordinated gene activity. Together, this approach allows me to distinguish between when gene copies are expressed, and the polygenic context in which they function. I found that paralog pairs occupied diverse functional contexts, ranging from coordinated expression in shared tissues to divergent network contexts and broad tissue expression. This diversity suggests that no single model of gene duplicate retention fully explains paralog retention. Instead, the processes described by different models likely act in combination, with their relative contributions varying among gene families and evolutionary time.

## Results

### Developmental series and the post-embryonic network

In this study I characterised post-embryonic development from three species of teleosts from different families. clownfish (*Ampriprion ocellaris,* Pomacentridae), grouper (*Epinephelus malabaricus,* Serrinidae), and zebrafish (*Danio rerio,* Danionidae) (Fig 1A). These fish have well described post-embryonic development (22–24), annotated chromosomal level genomes, and measured physiological and metabolic features across development (24–26). The post-embryonic development comprises the larva to juvenile transition in all three fish (Fig 1A). Thyroid hormone is a key regulator initiating metamorphosis across teleosts (27), and each species had well defined thyroid hormone peaks (24–26) allowing me to contextualise paralog expression in relation to the onset of metamorphosis. Using RNA-seq of the developmental time series, I then compared expression trajectories of genes using Spearman’s correlation and constructed a co-expression network for each species. The co-expression network characterised the entire developmental transition into sets of gene modules whose constituent genes have highly coordinated expression patterns, thereby representing groups of genes that function together across development (28). The gene expression trajectories estimated developmental timing of individual genes (or its copies), whereas the co-expression networks measured the integration or association with other genes across development. Therefore, they offer two complementary and distinct views of gene activity. I classified gene families based on the orthogroups identified using OrthoFinder (29). OrthoFinder identifies phylogenetic hierarchical orthogroups and maps inferred duplication events onto branches of a species tree, providing an approximation of duplication age in relation to species divergence (29). I therefore defined paralog pairs as pairs of genes from the same species assigned to the same orthogroup. On average, 22,000 expressed genes in each species, belonging to 15,300 orthogroups were placed into networks with module sizes ranging from 41 to 61 modules (Fig 1A).

**Fig 1:**
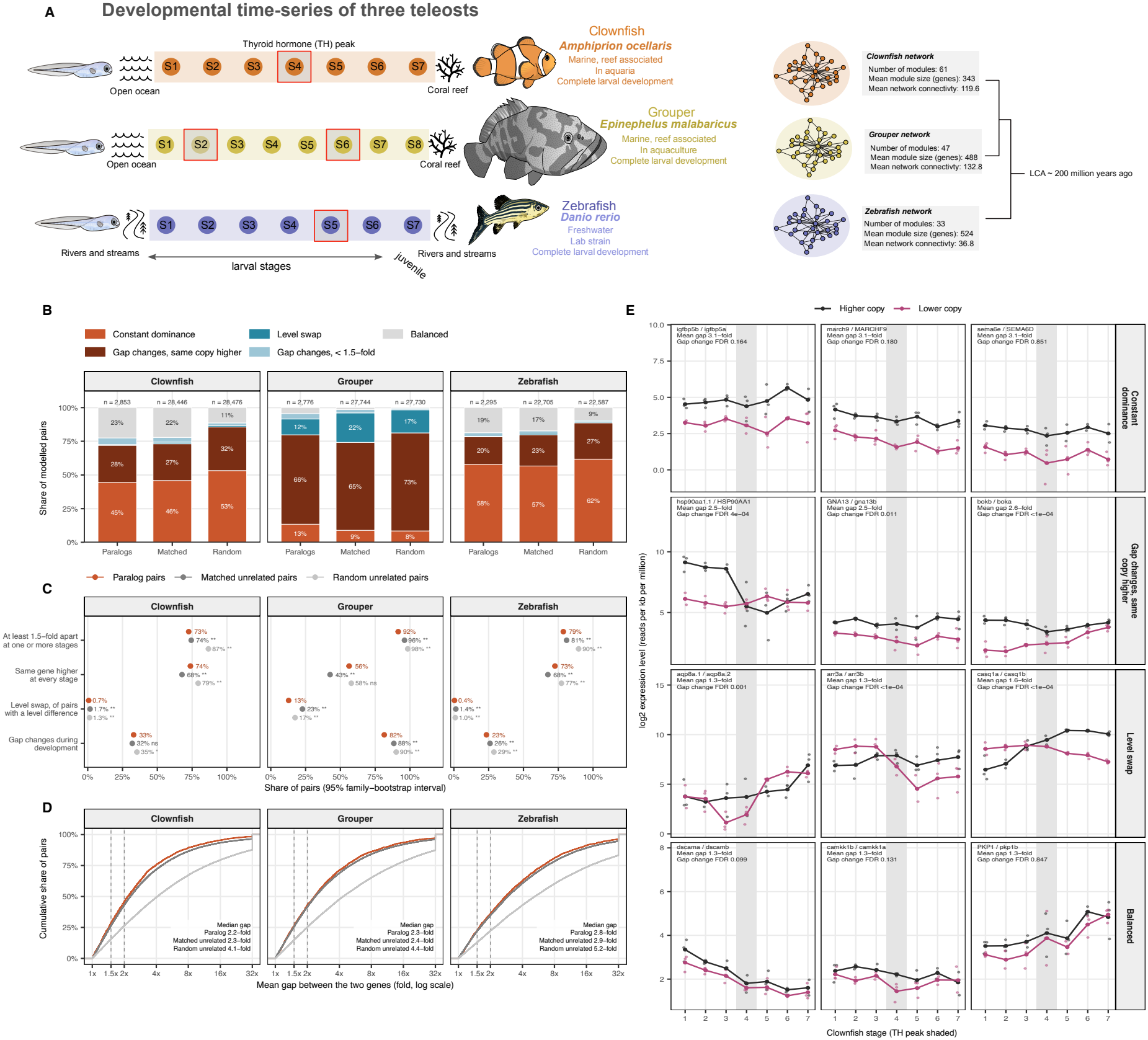
One copy typically dominates in expression level across post-embryonic development. (A) Experimental design and sampling. For each species, developmental stages (S1, S2, etc.) were sampled across the larva and juvenile transition. The networks were constructed for each species separately. The network diagrams are schematics and not an empirical network. The tree represents their phylogenetic relationship, with their last common ancestor dated to around 200 million years ago. Modified from (28). (B) Proportions of modelled expression level classes of paralog pairs, expression matched unrelated pairs, and random unrelated pairs. (C) The plot shows proportions of each pair that meet the criteria on the y-axis. It illustrates how the paralog pairs differ from the two baselines. Each point is labelled with its proportion. Asterisks on a baseline mark a significant difference from the paralog estimate in the same row (bootstrap P of paralogs minus baseline, BH-adjusted within species; *P ≤ 0.05, ** P ≤ 0.01, ns not significant). (D) Distribution of the gap between the two genes (|mean log2 ratio|), with the 1.5- and 2-fold lines and the median fold for each pair type. (E) Three typical clownfish pairs for each of four classes. Lines are stage means and points are the libraries.

### One copy typically dominates expression across development

I first asked whether paralog pairs of a two-copy gene family were expressed at similar levels through post-embryonic development. I compared the copies within each library, so that library size and composition were the same for both. For each pair at every stage, I tested whether one copy exceeded the other by at least 1.5-fold and if the gap between their expressions changed across stages. I compared paralogs with two baselines: pairs of unrelated genes matched to the two copies on mean level and dynamic range, and random pairs of expressed genes. In all three species, most paralog pairs had one dominant copy which was consistently higher across stages (Fig 1B). In grouper, the gap between copies changed across development for a majority of the families, but the same copy had higher expression throughout (Fig 1B). Grouper also contained a higher proportion of families whose copies swapped their expression level dominance. Compared to the random gene background, a lower proportion of paralogs showed copy divergence exceeding at least 1.5-fold (Fig 1C). In other words, paralogs were more similar in their expression levels than unrelated random genes.

The dominant copy also kept its expression dominance more often in paralogs than in unrelated expression matched genes (Fig 1C). Paralog pairs tended to swap their dominance less than the background sets. However, paralogs did diverge across development, with divergence rates slightly lower than the background pairs. Across development, the median gap between expression levels was far lower among paralogs than random unrelated genes (Fig 1D). For example, the median gap between paralogs across development in clownfish was around 2.2-fold, while for random genes it was almost double that at 4.1-fold (Fig 1D; two-sided Wilcoxon P < 0.0005 in each species). Therefore, while paralog pairs do differ in their expression levels across development, they do so less than unrelated genes, suggesting stronger regulatory integration. Figure 1E shows examples of these trajectory shapes in clownfish. The pattern remains unchanged at 2-fold threshold (Table S1 and S2). Copies with three or more families showed the same trend, with copies keeping the same rank order across stages more often than expected at random, and more often than matched sets of unrelated genes, in all three species (Fig. S1). Together, the results show that there are consistent differences in expression between paralogous gene copies, but these differences are less than compared to unrelated and expression matched genes.

### Paralogs share functional context more often than unrelated genes

I next characterised the functional context of paralogs using a trajectory based and a co-expression network-based estimate. Using OrthoFinder gene families of two to ten copies, I quantified similarities in expression trajectories of paralog pairs by estimating Spearman rank correlations (ρ) of their expression z-score across developmental stages. Each pair was compared to an expression matched baseline similar to the previous analysis. Expression trajectories of the paralog pairs were significantly different from those of unrelated expression matched genes (two-sided Wilcoxon P < 0.005; median values in Fig 2A), with the distribution of the two groups differing significantly across the range of correlation values (two-sided Kolmogorov Smirnov test P < 0.0005; Fig 2A). I divided paralog pairs into three classes based on their trajectory similarity: cohesive (the top 30% of genes with highest ρ), divergent (ρ ≤ - 0.5), and intermediate (everything else). I selected the top 30% to allow the cohesive set to contain the most similar paralog pairs in each species without restricting them to an arbitrary similarity threshold. On the other hand, I chose a threshold for the divergent set to select pairs that were truly opposing in expression trajectories (strongly anti-correlated), distinguishing them from noise. The intermediate set contained pairs with low correlation, low anticorrelation, or no correlation. It was unclear how to interpret such a heterogeneous class and therefore this set was kept as a residual bin. These criteria revealed twice as many cohesive and about half as many divergent paralog pairs as compared to expression matched unrelated genes (Fig 2B).

**Fig 2:**
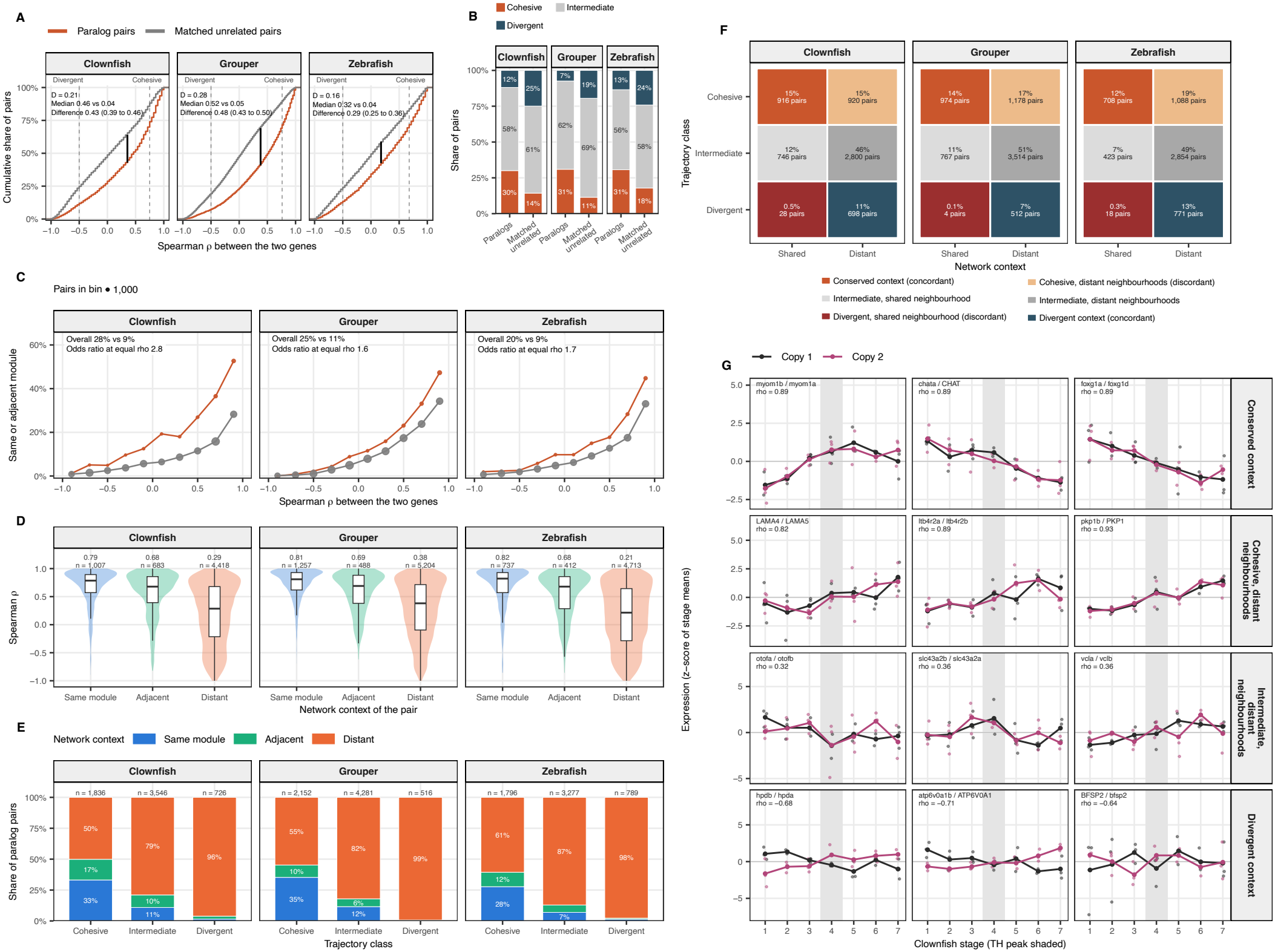
Paralogs share functional context more often than unrelated genes. (A) Paralog pairs have higher correlation in their expression trajectories. Cumulative distribution of ρ for paralog and expression matched unrelated pairs. The dashed lines represent the divergent and cohesive ρ thresholds respectively. The Kolmogorov-Smirnov statistic D is drawn as the largest vertical gap between the two distributions. The difference in median is shown with its bootstrap interval. (B) Share of paralog and expression matched unrelated pairs in each trajectory class per species. Both sets were classified using the same thresholds (each species’ paralog 70th percentile of ρ and ρ ≤ −0.5). For paralogs, cohesive is 30% by construction. The matched bar shows the share of null set genes at the same cuts. The divergent share uses a fixed cut and can be compared between species. (C) Paralog pairs tend to share network neighbourhoods more often than unrelated pairs at the same ρ. Share of pairs in the same or an adjacent module in bins of ρ. (D) Paralog pairs in the same module tend to have higher ρ. (E) Network level within each trajectory class (paralog pairs). (F) Combining the expression trajectory and network context gives six composite functional context categories. The proportion and number of paralog pairs in each species are labelled. (G) Examples of expression trajectories of each of the six composite categories.

I categorised the network context of paralogs by identifying pairs that were assigned to the same, adjacent, or distant modules in the developmental co-expression network (see methods). Paralogs were more often placed in the same or adjacent module as compared to unrelated expression matched genes (logistic regression odds ratios 3.9, 2.8, 2.3; P < 0.0005; Table S3). Since genes with similar expression trajectories would likely be placed in the same co-expression module, I compared the relative proportion of paralog and unrelated pairs placed in the same module at similar values of ρ. In all three species a higher proportion of paralogs were placed in the same module along the ρ distribution (logistic regression P < 0.0005; Fig 2C). Median ρ also varied across network context classes confirming that the network categories reflect differences in developmental trajectories of paralog pairs (Kruskal–Wallis test with family-block permutation, P < 0.001; Fig 2D, Table S4).

At least half of the cohesive paralog pairs had copies in distant modules (Fig 2E). However, the reverse was rare, with divergent pairs almost never sharing a module (Fig 2E). Trajectory class and network context were strongly related, with cohesive pairs overrepresented in same/adjacent modules and divergent ones almost always in distant modules (*χ^2^* test with family-block permutation; Benjamini-Hochberg P < 0.001 in each species, Table S5). Finally, I combined the two measures of functional context to classify paralog pairs into six composite categories (Fig 2F). The conserved context comprises pairs that were cohesive in trajectory and placed in the same module (concordant since both contexts were consistent). Roughly 14% of paralog pairs in each species belonged to conserved context cells. These pairs had highly coordinated expression across development (Fig 2G). The cohesive, distant neighbourhood category comprises pairs with cohesive trajectories but placed in different modules (discordant). On average, 17% of paralog pairs in each species belonged to the cohesive, distant neighbourhood category. The divergent context comprises pairs whose trajectory and network context were both discordant. These represented an average of 10% of the paralog pairs in each species that typically switched their dominantly expressed copy (Fig 2G).

The categories were also enriched for different functions (Fig S2). Conserved-context families were enriched for neurogenesis, cell–cell signalling and adhesion in clownfish, sensory organ and eye development in grouper, and cell adhesion and defence in zebrafish. Divergent-context families were enriched for lipid and organic-anion transport and fatty-acid metabolism in clownfish, and for protein modification and ubiquitination in grouper and zebrafish. Cohesive-distant families were enriched for G protein–coupled receptor signalling and nervous-system processes in clownfish, and for immune and stress responses in grouper and zebrafish. These composite categories also described additional expression and network properties (Fig S3).

Together this section shows that across post-embryonic development, paralogs share functional contexts more often than unrelated genes, even after accounting for similarities in expression levels. The combined trajectory and network analysis identified gene families whose copies have cohesive expression patterns and yet work in different functional contexts. It also identified families with divergent expression trajectories whose copies tend to change their dominant expression across development, with some showing a ‘switch-like’ pattern.

### Some divergent paralog pairs show ‘switch-like’ expression trajectories

Genes exhibiting a switch like pattern across development can be linked to regulatory shifts associated with environmental changes (30). Here I classified a switch as divergent paralog pairs in which expression dominance passes from one copy to the other; one copy goes down, and the other goes up, exactly once. Both copies had to change at least 2-fold so as to separate them from flat noisy profiles. This pattern is representative of a regulatory handover as opposed to several crossings which would involve trajectories weaving around each other. Of the divergent paralog pairs, 14% were confirmed as switches in clownfish, 22% in grouper, and only 6% in zebrafish (Fig 3A). In clownfish and grouper, a majority of the switches crossover in close proximity to their thyroid hormone peaks (Fig 3B). In zebrafish a high number of crossovers do take place within the window of the thyroid hormone peak, although they are comparatively less concentrated (Fig 3B). Examples of switch expression trajectories are shown in Fig 3C. The switches were enriched for genes with functions related to muscle development, amino acid transport, and immune processes (Fig S4). Across teleosts, these switches showed consistently high expression in muscle, liver, skin, and other digestive tissues, while being consistently lower in the brain and reproductive tissues (Fig 3D). I discuss the role and ecological importance of a few select switches (Fig S5) in the discussion section.

**Fig 3:**
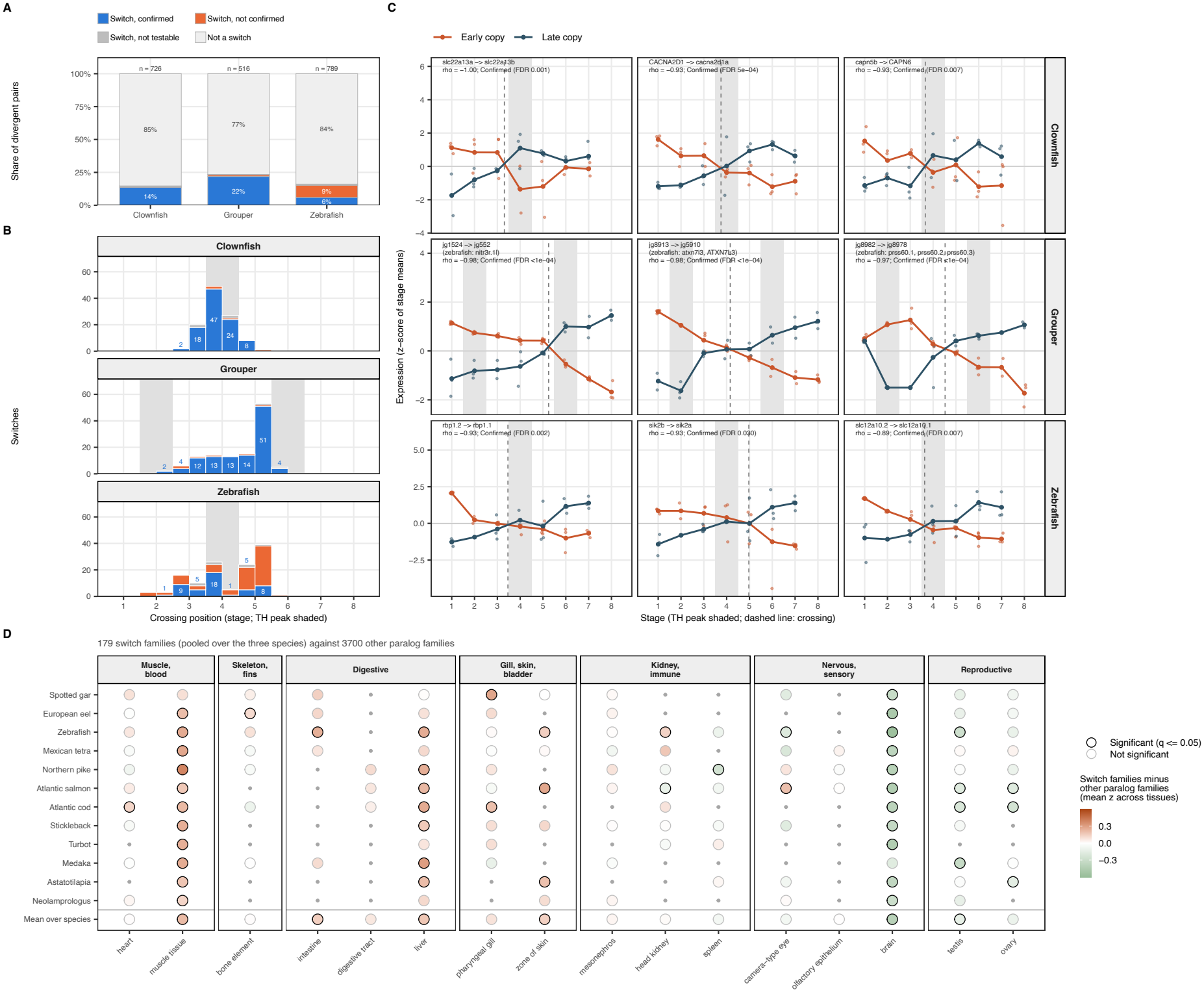
Switches are a special kind of divergent pattern. (A) A minor proportion of divergent pairs were confirmed as having a switch-like expression pattern. Pairs that did not pass the replicate ratio test were classified as ‘not confirmed’, pairs where one copy was silent or could not be quantified were classified as not testable. Most of the pairs were not switches. (B) Majority of the switching tends to take place in close proximity to the thyroid hormone peaks. In clownfish a majority are within the peak window, while in grouper they are focussed just prior to the second peak. (C) Examples of switches in each species. (D) Expression of the switch families across multiple fish species. The switch families of clownfish, grouper, and zebrafish were pooled (each family once). For each fish species and tissue in Bgee, a family’s value is the mean z-score of its orthologues’ expression across that species’ tissues. Colour is the mean of the switch families minus the mean of all other paralog families of the three species. The last row is the mean over all species. The black outline marks BH-adjusted P ≤ 0.05 (family bootstrap of the difference, 1000 resamples of switch and other families). The small grey dots denote tissues not sampled in that species. This plot only displays expression of the switches across species and tissues. It doesn’t claim the existence of the switches in the other species.

### Conserved context paralog pairs are tissue specific while divergent context ones are broadly expressed

Understanding where gene copies are expressed is crucial to establishing functional context and determining whether its activity is restricted to particular tissues or deployed across multiple biological systems (31, 32). To determine the breadth of tissue activity of the different categories of paralog pairs, I estimated tissue specificity (τ) (33) of gene families using their fish orthologs in Bgee. Each category was compared with an expression matching null of randomly drawn genes.

The conserved context gene families were the most tissue specific (Fig 4A). The median τ of these families exceeded the expression matched null, and mixed model estimates showed a significant species effect in all three species. The clownfish and grouper families had relatively high expression in tissues of the nervous system, and less expression in excretory and reproductive tissues (Fig 4B). The divergent context families showed the opposite trend. Their median τ was slightly below the null meaning that they tended to be more broadly expressed (this was not significant by permutation but was significant in the mixed model; Fig 4A). The gene families from all three species had low expression in nervous tissues (Fig 4B). Instead, their expression was spread across tissues of the digestive and immune system, as well as in the gills. The cohesive-distant families of clownfish were not more tissue specific than the null, but the families from grouper and zebrafish were slightly tissue specific.

**Fig 4:**
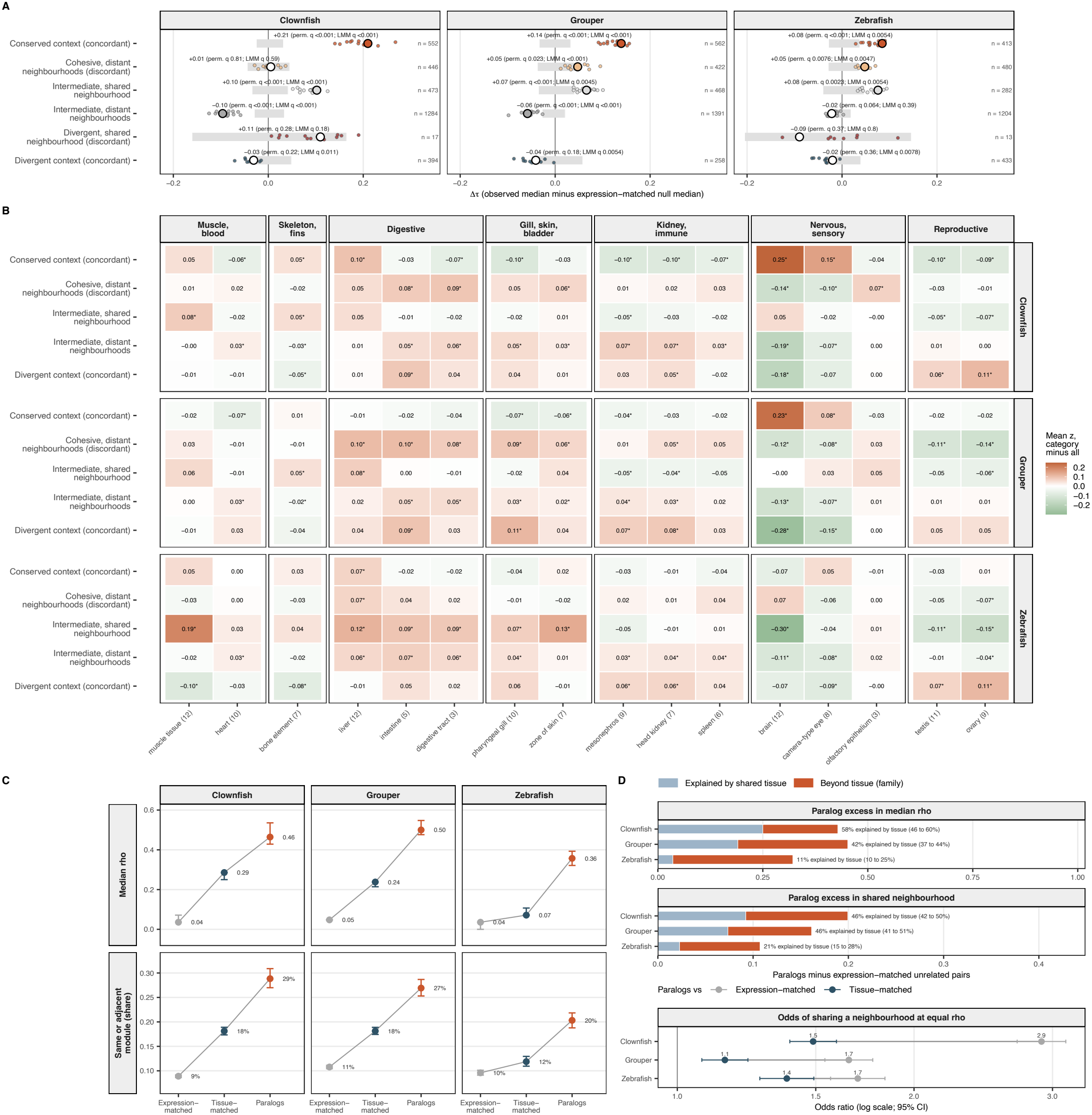
Conserved context paralog pairs are more tissue specific, and paralogs are more similar than highly expressed tissue-matched genes. (A) Δτ of each composite category against expression-matched random families. The large point is the median value of Δτ, ones with significant difference from the expression matched null are coloured. The smaller points are the estimate in each species in Bgee. The BH corrected P-values from the permutation test and the linear mixed model are labeled in the plot. The number of pairs in each class are labelled on the right. (B) The tiles plot shows which tissue each category’s families are expressed. For each fish species and tissue in Bgee, a family’s value is the mean z-score of its orthologues’ expression across that species’ tissues. Colour is the mean of the category minus the mean of all other paralog families in each species. (C) The panel displays the median ρ and the share of pairs in the same or an adjacent module of expression-matched unrelated pairs, tissue-matched unrelated pairs and paralogs, on the paralog pairs that have a tissue identity. Bars: 95% family-bootstrap intervals. (D) The bar plots show the part explained by shared tissue and the part beyond tissue, with the part explained by tissue (and its interval) as labels. Odds ratio that a paralog pair shares a neighbourhood relative to an unrelated pair with the same ρ, against expression-matched pairs and against tissue-matched pairs. The odds ratios come from a logistic regression of shared neighbourhoods on a natural spline of ρ and pair type. The bars are Wald 95% confidence intervals.

The clownfish and grouper families tended to have higher expression in the digestive system, while having lower expression in the nervous system. The differences in tissue specificity observed in zebrafish, particularly among paralogs with conserved contexts, could be attributed to the more drastic post-embryonic remodelling undergone by clownfish and grouper. During this transition, the nervous system is reorganised to accommodate the changing physiological and ecological demands of the juvenile fish (27). The coordinated expression of these paralog pairs may therefore contribute to neural remodelling and maturation, potentially explaining their stronger association with neural tissues in clownfish and grouper.

An obvious caveat in this study is the use of whole-body samples. As the animal grows, the relative contribution of tissues changes. As a result, genes specific to a single tissue can rise and fall in expression simply due to changes in tissue composition across developmental stages, ultimately affecting its contribution to the sampled RNA. This could cause genes to look highly cohesive irrespective of their relatedness (whether paralogs or not). The high ρ of paralog pairs and their propensity for co-expression within the same module could reflect restricted tissue expression rather than shared regulation. To test this, I compared paralogs with unrelated pairs where each copy was matched to its top adult tissue and tissue specificity, as well on expression level and amplitude. Tissue identity was taken from adult zebrafish tissues in Bgee, using zebrafish orthologs for the clownfish and grouper gene families. Tissue matched pairs had higher median ρ and were more often in shared modules than unrelated expression matched pairs, but paralog pairs still exceeded them (Fig 4C).

Shared tissue accounted for 58%, 42%, and 11% of paralog excess in ρ and 46%, 46%, and 21% of the excess in shared neighbourhoods across species respectively (Fig. 4D). At equal ρ, paralogs were still more likely (odds ratio >1) than tissue-matched pairs to share the same neighbourhood. Using medaka and stickleback orthologs to classify top tissue yielded the same results (Fig S6). Therefore, shared tissues explained part of the cohesive nature of paralog pairs, with a substantial proportion of gene family effect still remaining in each species.

### Functional context diverges with gene age

The previous sections established different functional contexts of paralog pairs and their tissue distribution. In this section I investigated the relationship between duplication age and placement of pairs into their respective functional context categories. I dated each pair by the duplication nodes that split its copies on the Orthofinder gene trees, using a dated species tree of ten vertebrates (see methods). Nearly all pairs were dated, and I grouped those with good node support into four major age classes: bony vertebrate, ray-finned, teleosts (3R; the teleost whole genome duplication), and post-teleosts (Fig 5A). I did not use the duplication on the species terminal branches because the age estimations can be imprecise and might include annotation artefacts. Placement into a functional category was modelled on age class as an ordered score, with random effect intercepts for family and duplication events.

**Fig 5:**
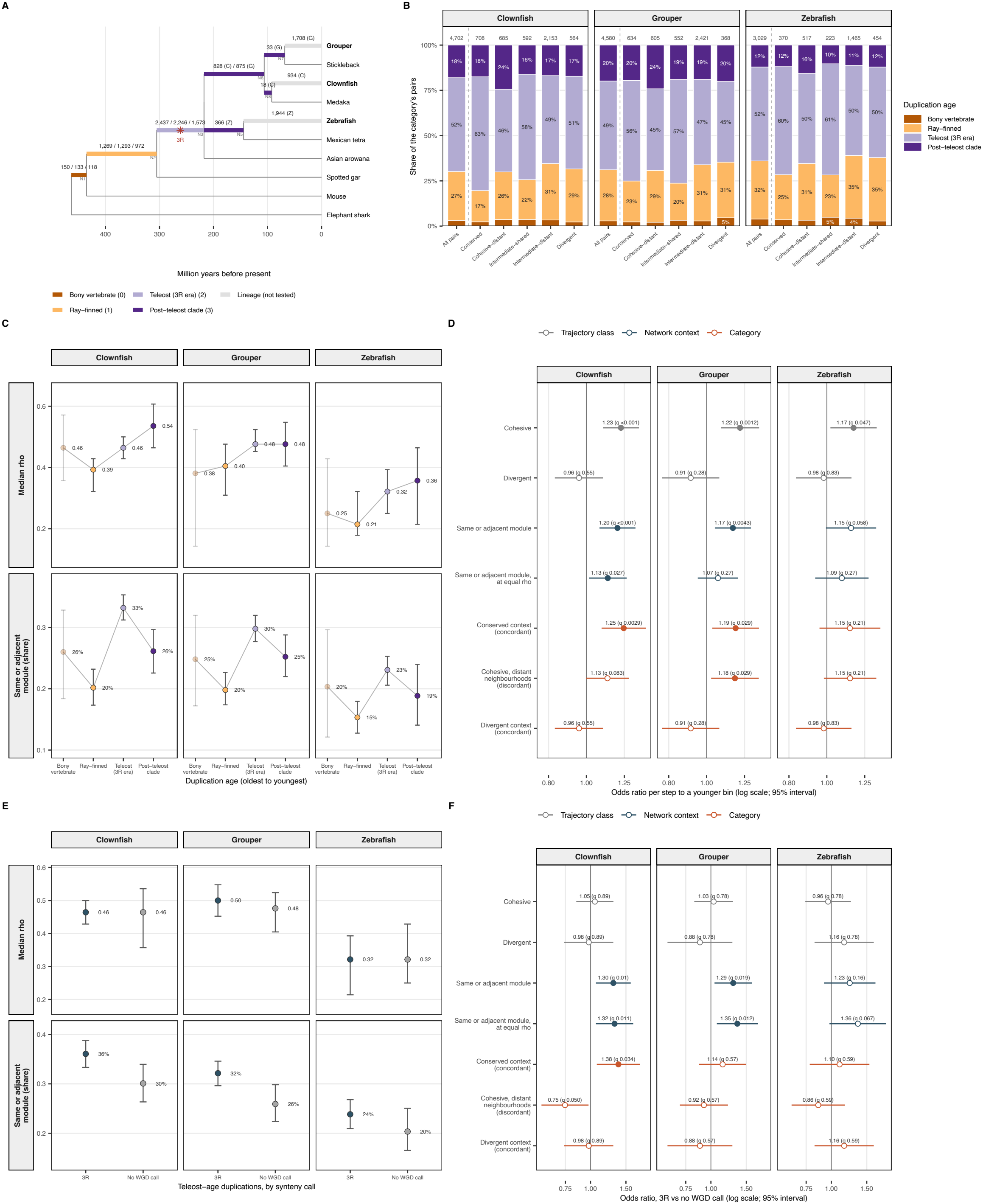
The functional context of paralogs diverges with age. (A) The dated species tree, with duplication branches colored by age, the number of dated pairs on each branch, and the teleost genome duplication (3R) marked on the teleost stem branch. Gene families were identified using these 10 species (B) The age composition of each category. The proportion of the category’s pairs that come from each age bin, with all pairs as a reference bar. (C) Changes in median ρ and the share of pairs in a shared neighbourhood, with 95% family-bootstrap interval for each age class. The estimates for the bony-vertebrate branch is highly uncertain and therefore has reduced opacity to improve contrast of the other age categories. (D) The trend models showing the odds ratio when moving from older to younger age categories. The values in the brackets are BH adjusted P-values.

Thus, the odds ratios describe the change in categories when moving from older to yonder duplicates.

In all species, about half of the dated pairs duplicated on the teleost branch (Fig 5A). This branch contained the teleost-specific genome duplication, and most strict zebrafish 3R ohnologs were dated to this class (Fig S7, Table S6). Duplications originating in the bony vertebrate branch were rare. The functional categories contained pairs of different ages. Most of the conserved-context pairs came from the teleost-age duplication branch, while less were from the ray-finned and post-teleost branches (Fig 5B). The cohesive pairs in distant neighbourhoods contained comparatively more post-teleost duplication pairs. Intermediate-shared neighbourhood pairs also contained a higher proportion of copies from the teleost branch. The divergent-context categories had similar composition to all paralog pairs. Therefore, categories in which copies share a network neighbourhood generally contain more teleost-age duplications.

Trajectory and shared network context varied with age. Trajectory similarity was generally higher in younger duplicates, with teleost and post-teleost pairs having higher similarity than ray-finned pairs (Fig 5C). The teleost pairs in all three species also shared a module neighbourhood more often (Fig 5C). The bony vertebrate class contained too few families, making its estimate highly imprecise with intervals overlapping every other class. This can explain the dip from the bony vertebrate to the ray-finned branch. Despite this, younger duplicates were consistently more cohesive. The younger pairs in all three species had higher odds of being cohesive, whereas the odds of being divergent did not change (Fig 5D). Therefore, the older copies generally lost their cohesive trajectories without necessarily becoming divergent (anti-correlated) in their trajectories, instead becoming more intermediate (Fig S8). Younger copies in clownfish and grouper also had higher odds of sharing a network neighbourhood, however, this trend was weak at equal trajectory similarity and only significant in clownfish. This suggests that copies can move away from shared network neighbourhoods as their expression trajectories diverge. For the composite categories, younger copies of clownfish and grouper had higher odds of being significantly conserved, with copies in zebrafish tending to the same direction. Copies showed weaker trends for the cohesive context in distant neighbourhood class, and the divergent context showed no significant trend. With additional covariates such as expression level, expression difference, amplitude, and excluding the bony vertebrate class, all trends kept their same directions (Fig S9).

Among the duplications in the teleost-age branch, I compared pairs from the 3R whole genome duplication with pairs of the same age that were not from the 3R. The duplication labels were from synteny-based ohnolog lists of zebrafish, stickleback and medaka (Table S7). The two groups had similar expression trajectories, but 3R pairs more often shared a network neighbourhood (Fig 5E). The 3R copies in clownfish and grouper also had significantly higher odds of being placed in similar modules, while the copies in zebrafish also tended to the same direction (Fig 5F). In clownfish, the 3R copies were also more often in conserved context. Therefore, copies from the teleost whole genome duplication occupied similar parts of the post-embryonic developmental network more often than other copies of the same age, even if their trajectories did not differ.

## Discussion

Gene expression measures the activity of a gene, and comparing expression patterns offers a window into gene function. However, this window is only as good as what it allows us to see into. Studying expression dynamics during post-embryonic development in teleosts offers a window into the combined effects of ecological and developmental remodelling. Thereby, allowing us to understand ecology and development could have potentially influenced gene duplicate evolution. Beyond just characterising the functional expression domains of paralogs, the results of this study are reminiscent of several patterns predicted by popular models of gene duplicate retention.

The dosage sensitivity model predicts that paralogs should have high transcriptional co-regulation, since altering the dosage of a single copy should be deleterious (5). The conserved class of paralogs have almost identical expression trajectories and function in the same network context. Dosage sensitivity can offer a likely explanation for this highly coordinated developmental expression pattern. This class of paralogs are also highly tissue specific. This could mean that their dosage requirement is essential for the development of certain tissues, which in our case was primarily neural tissue. Interestingly, genes with functions related to the nervous system also had the most coordinated developmental trajectories during embryogenesis in zebrafish (20), suggesting a likely general dosage requirement for tissue development. The dosage-balance model also predicts preferential retention of dosage-sensitive genes after whole-genome duplication (5), potentially explaining the high proportion of teleost 3R-derived duplicates observed in this class. Early-rediploidising salmonid ohnologs also showed a low expression divergence in the brain, suggesting constrained paralog expression in the brain can originate early after whole genome duplications (34). The conserved paralog pairs in this study therefore provide promising candidates for experimentally testing the effects of altered gene dosage.

The duplication-degeneration-complementation (DDC) model describes how accumulating variation in regulatory regions can facilitate the preservation of gene duplications by partitioning the ancestral function among copies, leading to subfunctionalisation (2). Similar to how the divergent tissue expression of *eng1* and *eng1b* genes in zebrafish was early evidence for subfunctionalisation (2), the differences in expression profiles of paralogs during post-embryonic development could be interpreted as a difference in functional expression domains. The cohesive divergent classes could be candidates for copies retained by DDC due to their distant network contexts. The paralogs in this class can be interpreted as responding to the same developmental timing but functioning in different biological systems. This could occur through the mutations primarily accumulating on enhancers (or other regulatory regions) that alter the tissue and site of expression. The comparatively lower tau compared to the conserved context class also reflects the broader functional potential of the gene duplicates. However, this still begs the question, which ancestral function got partitioned? Cross tissue expression profiles of ohnologs between gar and zebrafish do show some patterns of expression compensation between zebrafish ohnologs (Fig S10); however, whether this represents a change from an ancestral state isn’t clear as the gar itself has also evolved since its divergence with teleosts. A more robust test would be to compare ohnologs and small-scale duplicates across the same tissues in clownfish, grouper, zebrafish, and gar, coupled with an estimation of regulatory region complexity (e.g. number of different enhancers and their sequence variation).

The switch-like patterns of some paralog pairs represent a specific kind of functional divergence that may reflect different functional requirements of larvae and juveniles. For instance, zebrafish replace embryonic globins to the adult globins during embryo-to-larva and larva-to-adult transition (35). I recovered the same switch for both alpha and beta globins (Fig S5). These changes accompany a broader respiratory transition where the early larva, which relies primarily on cutaneous oxygen uptake, increasingly shifts to using gills for respiration (36). Although I couldn’t classify the clownfish orthologs as having a switch-like pattern, their expression peaks at the onset of metamorphosis, with a reduction towards reef settlement. In a related anemone fish species, haemoglobin switching coincided with declining oxygen uptake and increasing hypoxia tolerance before reef settlement, implying a transition from supporting sustained swimming to tolerating nocturnal reef hypoxia (37)

The myosin and troponin I switch observed in clownfish coincide with the thyroid hormone peak, hinting at coordinated changes in muscle composition during metamorphosis (Fig S5). Similar transitions have been reported in sea bream where thyroid hormone signalling mediates a transition from larval fast troponin T to adult forms, alongside changes in myosin light chains observed in multiple species (38). Such changes may accommodate different locomotor demands. Swimming mode changes as fish grow, and developmental myosin may possess actin-binding or ATPase properties suited to larval swimming (39). In anemonefish, the high swimming demands of pelagic life give way to reduced oxygen uptake before reef settlement (37), while clownfish metamorphosis involves a shift towards lipid-supported aerobic metabolism (26). The muscle paralog switches identified here may therefore contribute to coordinated changes in locomotion and energy use during this transition. I also observed a handoff in keratin genes in clownfish which parallels changes in larval keratin expression during epidermal remodelling in halibut metamorphosis (40).

While the switch-like patterns can arise through DDC, a more parsimonious explanation could be that such patterns facilitate ecological transitions during post-embryonic development and hence have been retained for this role. Models of duplicate retention primarily focus on the molecular and genetic mechanisms contributing to retention. The ecological context is usually not elaborated on. Although some models explicitly incorporate ecological change (41), linking the retention mechanisms to the functions of paralogs under different ecological conditions remains a substantial challenge. Studies of post-embryonic remodelling can offer a potential opportunity to elaborate this link as changes during this transition typically accompany changes in ecological niche (21).

## Conclusion

Genes do not work in isolation. The developmental importance of gene duplicates depends both on their expression dynamics and their relationships with other genes. By combining trajectory and network analyses, I identified paralog pairs with coordinated timing and shared network contexts, pairs with similar timing but distinct network contexts, and pairs that diverged in both. Elaborating this polygenic functional context suggests that duplicate evolution can involve both divergence between copies and their sustained integration into similar developmental programmes. This diversity is consistent with a view that no single model provides a universal explanation for duplicate retention. Instead, the mechanisms described by different models likely contribute to varying degrees among gene families, acting together or sequentially over evolutionary time. Retention may therefore arise through different combinations of dosage requirements, overlapping contributions, and functional specialisation.

## Materials and Methods

### Data collection

The developmental data was obtained from three studies (clownfish: (26), Grouper: (24), zebrafish: (28)). The clownfish were wild caught and raised in aquaria, the grouper were raised in aquaculture, while the zebrafish was the common AB lab strain. Grouper genome and annotation were from its study (24), while all other annotations were from ensembl release 116.

### Quantification and filtering

I quantified gene expression using kallisto (v0.46.1 (42), with bootstrap replicates, and summarised it to genes with tximport (43). Genes with CPM > 0.5 in at least three libraries were kept. Counts were TMM-normalised (44) and transformed to log-CPM with edgeR (45). Loci with identical counts in every library were collapsed to one.

### Orthology and paralog pairs

I defined gene families using the Orthofinder hierarchical orthogroups (HOGs) (29). I ran Orthofinder on ten species (Fig 5A) using a dated species tree from timetree.org (46). I used the gene trees inferred from alignments in Orthofinder. Since the analyses were done for each species individually, I did not restrict the analysis to families present in all three species. Instead, for every expressed gene I took the mean log2 CPM at each stage and removed the lowest 10% of genes based on across-stage variance. I excluded families with more than 10 copies.

To estimate the difference in paralog expression dominance of two copy gene families, I compared two copy paralog pairs within each library. Since both copies were from the same sample, library size, sequencing depth, and RNA quality affected both copies the same way. For every library I took the log2 ratio of the copies. It was computed as:

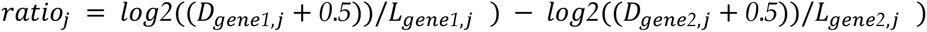

gene1 and gene2 are the paralog pairs in library j, where D is count divided by kallisto bootstrapped overdispersion (to account for compositional bias), and effective length L in kb. I added a pseudocount of 0.5. The ratio represents fold expression where 0 means the two copies have equal expression, a ratio of 1 means gene1 has twice the expression of gene2, and -2 would mean gene2 has four times more expression as gene1. Using this ratio I compared level differences to detect whether one copy was higher than the other by at least 1.5 fold. For every pair I used a linear model of log ratio across libraries with one mean per stage (∼0 + stage). For level difference I used the limma::treat test per stage which detected log fold change exceeding the 1.5 threshold. To determine if the gap between copies changed across development I used a moderated F-test. False discovery rates were controlled using Benjamini-Hochberg (BH) correction. For the test of stability, I simply checked if there was a change in sign at stages where there was a significant difference between the copies. A change in sign meant the dominant copy across development had changed. I classified the paralogs into 5 classes; Constant dominance: One copy was 1.5 times higher at one or more stages and the gap did not change significantly across stages. Gap changes, same copy higher: the gap changed significantly over development, but the same copy was higher. Level swap: Each copy was significantly higher at some stage, but the copies changed which one was higher. Gap changes, higher than 1.5-fold: Gaps between copies changed significantly higher than 1.5-fold. Balanced: The gap between copies didn’t reach 1.5-fold, and there was no change across development. I compared the estimates of paralog pairs against two baselines. For the expression matched unrelated genes, I took 10 pairs of unrelated genes that had similar expression to a paralog pair (based on decile bins of mean expression) and then computed the same log2 ratio. The expression matched unrelated pairs had expression levels at the same dynamic range, therefore the expression gaps between these unrelated copies was about the same as paralogs pairs by construction. This baseline accounts for similarity in expression level. The random baseline was made using two random genes, used to compare differences between highly different unrelated pairs and paralogs. Paralog pairs were resampled 1000 times together with their baseline pairs. The intervals between the paralogs and baselines values are compared to get a bootstrap P-value.

For families with three or more copies, I ranked the copies by their mean expression level at each stage and quantified the conservation in across stage ranking with Kendall’s coefficient of concordance (W) (47). I obtained a null by randomly shuffling the ranks of copies at each stage (9,999 permutations), and also used expression matched sets, and compared W against them using a sign test across families.

### Trajectories and trajectory classes

I compared developmental trajectories of paralogs using Spearman’s correlation of z-scores. I also computed the Spearman correlation of their stage-to-stage changes (change correlation). I counted the number of times the sign changes between the ordered stage-to-stage differences to get an estimate of crossing of expression profiles. The point of crossover was interpolated based on when the higher copy crossed the lower copy. I then categorised pairs into three trajectory classes. Cohesive, ρ at or above the 70th percentile of the species’ pairs. Divergent, ρ ≤ −0.5, so the two profiles move in opposite directions. This cut is absolute, so the share of divergent pairs can be compared between species. Intermediate, all the remaining pairs. I tested independence between the expression level categories and the trajectory categories using a chi-square test. Since expression level and dynamic range both affect ρ, I drew ten unrelated pairs whose first gene came from the same bin as the first copy and whose second gene came from the bin of the second copy, using deciles of mean log2 CPM × deciles of amplitude (100 bins over all genes of the species). The two genes of an unrelated pair shared no orthogroup and could include single-copy genes. I then used Kolmogorov–Smirnov and Wilcoxon rank-sum tests to compare differences in ρ between paralogs and matched pairs with. I resampled families and their matched sets 1,000 times to get a 95% interval for the difference in median ρ.

### Co-expression networks

I build co-expression networks for each species individually using WGCNA (48). I log-transformed CPM values with a pseudocount of 1e-5 to and used Co-expression Batch Reduction Adjustment (COBRA) (49) to decompose the covariance structure of the time-series expression data. COBRA represents gene–gene covariance through an eigendecomposition, yielding a matrix of eigenvectors that describes the major axes of transcriptomic covariance across samples. For each species I selected the highest soft-thresholding power using the pickSoftThreshold function. I then built a signed adjacent and signed topological overlap network and used a minimal module size of 50 and merged modules with eigengene dissimilarity of 0.25. Based on the module assignment of paralog copies, I identified pairs that were in the same module, adjacent modules (different modules whose eigengenes have correlation >= 0.5), or distant modules (eigengene correlation < 0.5). Same or adjacent modules are a shared neighbourhood. The P-values for the chi-square test were obtained from a family-block permutation (2000 iterations) where the network labels of families were exchanged between families with the same number of pairs. To compare paralogs with matched unrelated pairs, I fitted a logistic regression of sharing a neighbourhood on pair type.

### GO enrichment

For each species and category, I tested the families with a pair in the category against a background of all families with a pair in that species’ network. A family with pairs in several categories were counted in each. Families were mapped to GO through their zebrafish annotations. I used a hypergeometric test with BH-adjusted P values, implemented in clusterProfiler https://github.com/YuLab-SMU/clusterProfiler.

### The switches

To be classified as a switch a pair had to be in the divergent class, the z-scored profiles had to cross exactly once, and both copies had an amplitude of at least 1 log2 CPM, so the crossing was not noise on flat profiles. For robustness, I tested each switch on replicate libraries with the copy-ratio model described in the paralog pairs section. I used a moderated F-test to determine whether the log2 ratio of the copies changed across stages, and BH-adjusted the P values over all modelled pairs. A confirmed switch was one whose FDR < 0.05. I did not test pairs if their overdispersion was above 5, or whether one of the copies were not expressed at any stage.

### Gene expression comparison and tissue specificity

To study gene expression of the gene families in each of the categories, I used multi-tissue RNA-seq data from multiple species of fish using the Bgee gene expression database (50). Expression data was restricted to adult fish with at least 5 different tissue types. Zebrafish gene families were directly compared with zebrafish genes in Bgee, whereas the clownfish and grouper families were based on expression of orthologs. For every family in every Bgee fish species I computed tissue-specificity τ, on log2(TPM + 1) across that species’ adult tissues. Genes whose expression were below 2 log2TPM were excluded. A family’s value in a Bgee species was the mean tau of its genes, and its overall value was the median over the Bgee species in which it was scored, requiring at least six species. I compared families from each of the functional categories with random sets of families of the same size drawn from the other families of the species, matched on expression level (20 bins of maximum expression, 10,000 draws). Δτ is the category’s median τ minus the median of the random sets. The two-sided P-value was the fraction of random sets whose median deviated from the null median at least as much as that of the categories’ (plus one, over draws plus one), BH-adjusted over categories and species. I did not test categories with fewer than 10 scored families. I also fitted a linear mixed model of τ in each Bgee species on category membership and maximum expression, with random intercepts for Bgee species and family, and tested membership with a likelihood-ratio test. For each gene in a family, I estimated the z-scored expression across the tissues of its Bgee species, averaged the z-scores over all the family’s genes, and then over the Bgee species that sampled the tissue. For each category and tissue, I took the mean of the category’s families minus the mean of all families of the species. I tested this difference by permuting category labels among the species’ families (10,000 permutations, two-sided, BH-adjusted over tissues, categories and species). For the switches in Fig 3D, I pooled the switch families of the three species (each family once) and compared them with all other paralog families. For each Bgee species and tissue, the value was the mean z-score of the switch families minus that of the other families. I independently resampled the switch and other families (1000 iterations), and obtained a two-sided bootstrapped P value, BH-adjusted.

### Accounting for tissue composition

In whole-body samples, two genes restricted to the same tissue can rise and fall together as that tissue’s share of the body changes. Thus, they can look cohesive and can tend to share a module irrespective of their co-regulation as paralogs. While this is expected, I needed to be able to test whether there is a specific effect of paralogy that explains their coordinated expression, beyond that of unrelated genes that have similar tissue restricted expression. To test for the effect of paralogy, I compared each paralog pair with unrelated pairs matched on where their genes are expressed in adult fish, as well as on expression level and amplitude. I used Bgee adult zebrafish tissues. Each gene’s identity was its top tissue, and its τ. For zebrafish genes I used the gene’s own profile. Clownfish and grouper copies could not be matched one-to-one to zebrafish genes, so I gave each gene the mean log2(TPM + 1) profile of the zebrafish members of its family; both copies of a pair therefore carry their family’s identity. For each paralog pair I drew ten unrelated pairs, the first gene matched to the first copy and the second gene to the second copy, on top tissue × τ tercile × expression quintile × amplitude tercile. The two genes of an unrelated pair shared no orthogroup. I then compared median ρ and the share of pairs in a shared neighbourhood between paralogs, expression-matched pairs (restricted to the same paralog pairs) and tissue-matched pairs. The share of the paralog excess explained by tissue was share explained = 1 - (excess over tissue-matched pairs/excess over expression matched pairs). I also fitted a logistic regression with a spline of ρ against tissue-matched pairs, that modelled paralogs sharing neighbourhoods more often than same-tissue unrelated pairs with the same ρ. I used 1,000 family-bootstrap resampling to get uncertainty intervals. Since clownfish and grouper are not in Bgee, I also checked how the results would vary if I relabelled the tissue identity of their genes using medaka and stickleback data. These species are much closer relatives than zebrafish. Medaka and stickleback have fewer tissues sampled in Bgee, so I compared each with zebrafish labels restricted to the same tissues; this separates the effect of losing tissues from the effect of the closer relative. With a close relative, many copies have their own orthologue (OrthoFinder Orthologs tables), so I also gave each copy the mean profile of its own orthologues and compared these copy labels with family labels from the same species, on pairs whose copies both have an expressed orthologue. Within each comparison, all label sources were compared on the same paralog pairs and the same bootstrap resamples.

### Analysis of duplication age

I dated each pair by the duplication node that separates its two copies on the Orthofinder gene trees. Orthofinder places every duplication node on a branch of the dated species tree and gives it a support value. I grouped the branches into age classes, from oldest to youngest. I used pairs with node support ≥ 0.5 and that were present in the developmental networks. I labelled gene pairs that originated from the teleost whole genome duplication using the synteny-based ohnolog lists from the OHNOLOGSv2 database (51). I used labels from the 3R pairs for zebrafish, stickleback and medaka, and 2R pairs for zebrafish, spotted gar and mouse, in strict and intermediate versions (intermediate contains strict). For each event and species with an ohnolog in the list, I looked up pairs that were present on either branch following a duplication event. Pairs that were separated on both sides of the event and were in the list were classified as ohnologs, while pairs that were on only one branch, or lost in a branch, were classified with a no WGD call. Every paralog pair separated by an event got the event’s label. Using stickleback and medaka, which are percomorphs like clownfish and grouper, labelled events in which zebrafish lost a copy.

I gave each age class an ordered score and used a logistic mixed model to model the relationship between category placement and duplication age. I also used random intercept for family and event since duplication pairs are not independent. I used a model with a natural spline of ρ for the equal class ρ estimate. The P-values were BH-adjusted within species and outcome set. For each age class I also computed median ρ and the share of pairs in a shared neighbourhood, with 95% intervals from 1,000 family-bootstrap resamples within the class. Within the teleost class, I compared pairs from 3R events with pairs from events with no WGD call, leaving out 2R, conflicting and unclassed events. I used the same mixed models with the 3R classification as the response variable instead of age. The default models had no covariates and thus only estimated the total age effect. I ran several additional models using expression level, expression difference, and amplitude as covariates, and excluding bony vertebrate class, all trends kept their same directions

## Data availability

All data and code required to reproduce this study can be found in: 10.5281/zenodo.24527981.

## Author contributions

AB designed the study, analysed the data, and wrote the manuscript.

## Acknowledgements.

Thank you to Marc Robinson-Rehchavi for feedback on the manuscript.

## Supplementary material

**Fig. S1:**
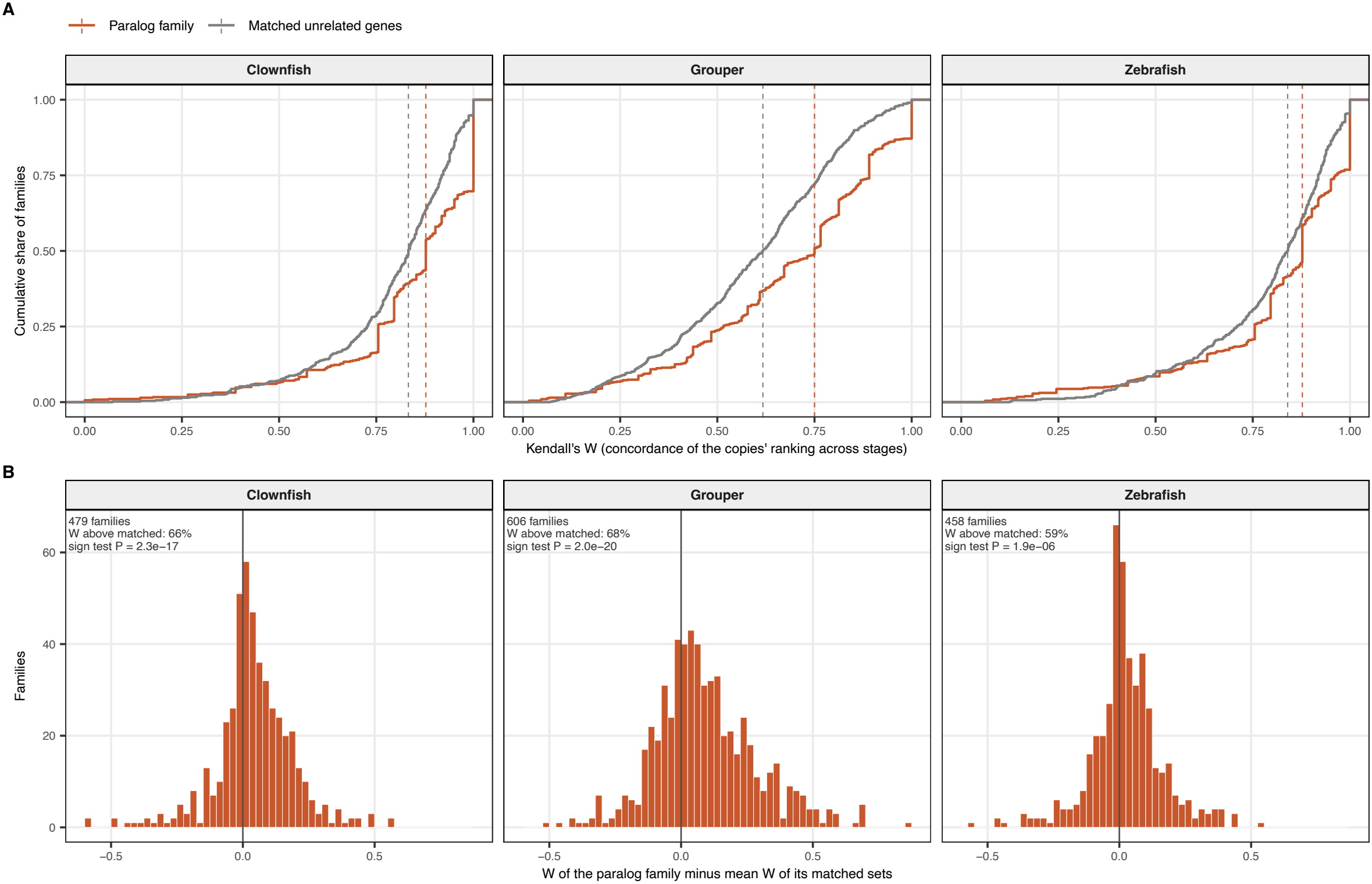
The copies of larger families keep their rank order across development. For each family with three or more copies, the copies were ranked by mean expression level at each stage. I then used Kendall’s coefficient of concordance (W) to measured how consistent the ranking was across stages (1, the same order at every stage). Each family was compared with 10 sets of unrelated genes, each copy replaced by a random gene from its bin of mean level × amplitude. (A) Cumulative distribution of W for paralog families and for the mean W of their matched sets; dashed lines, medians. (B) W of each family minus the mean W of its matched sets; labels, number of families, share above their matched sets and two-sided sign test.

**Fig. S2:**
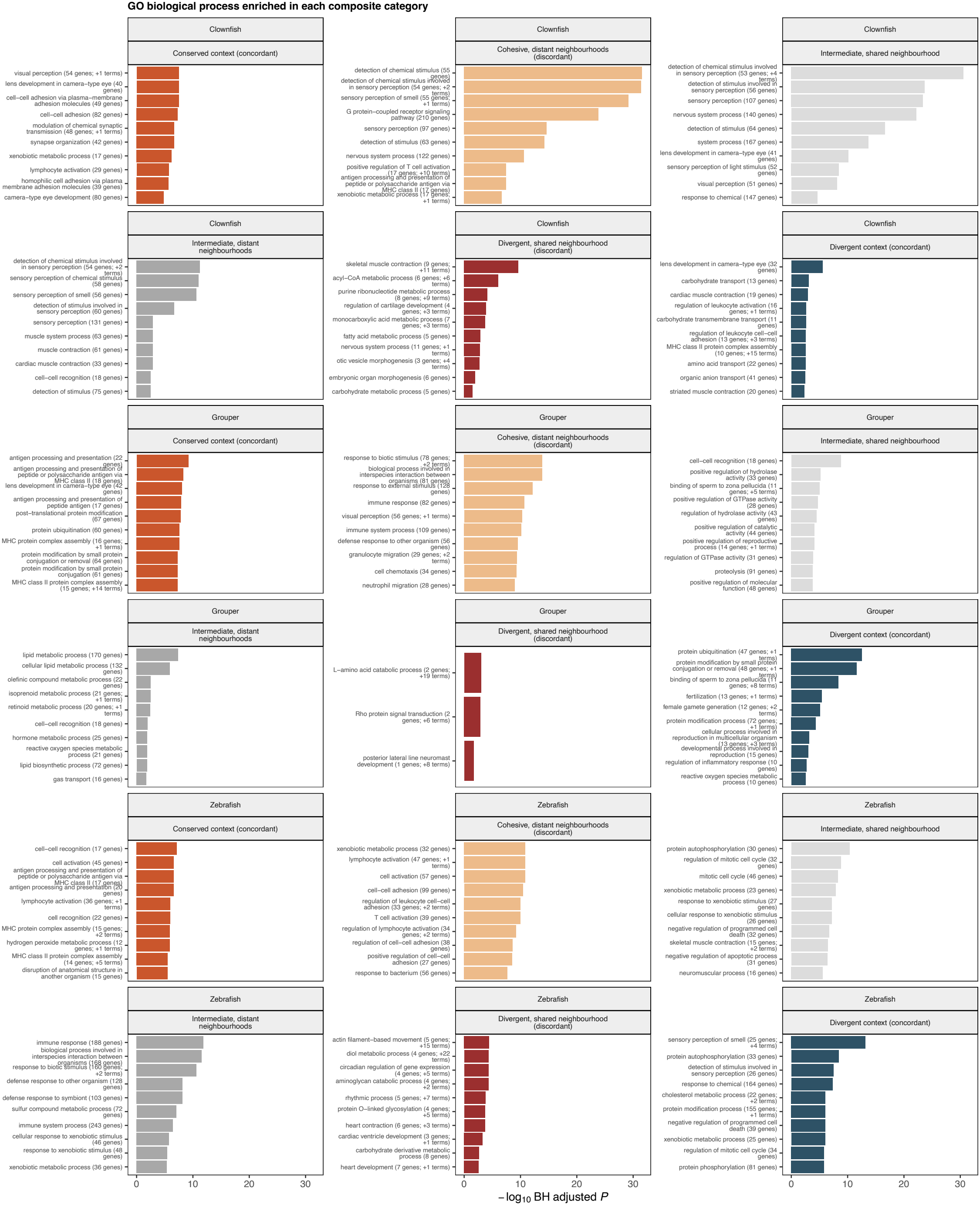
Gene Ontology enrichment of the composite categories. Biological-process terms enriched among the families of each category (zebrafish annotations at orthogroup level; universe, the families with a pair in the species’ network-context table; BH q < 0.05, at least 10 genes; redundant terms collapsed).

**Fig. S3:**
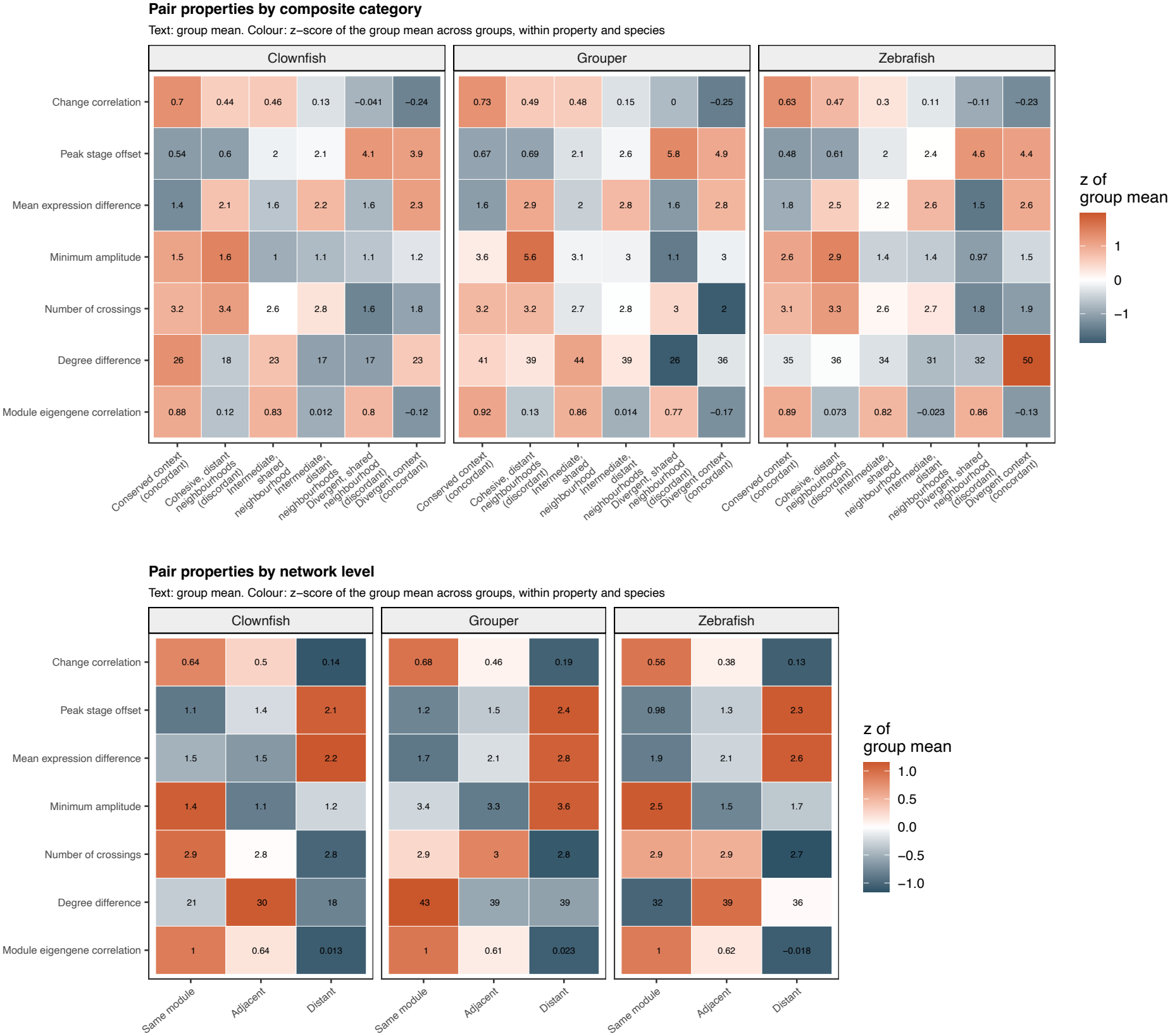
Additional properties that distinguish the composite categories. Top panel: Standardised group means of pair properties not used to define the categories (change correlation, peak stage offset, mean expression difference, minimum amplitude, number of crossings, network degree difference, module eigengene correlation) for the six composite categories, per species. The goal is to see whether the categories split pairs based on properties not used to explicitly define them. This can be considered as a sanity check to ensure that the categories are indeed capturing differences in multiple gene expression and network properties across development. Bottom panel: The same properties for the three network levels (same module, adjacent, distant; eigengene correlation shown for reference only, as it defines the levels). Tests were similar to Fig 2D and Table S4; Kruskal–Wallis with family-block permutation, and pairwise Wilcoxon rank-sum tests, BH-adjusted within property and species.

**Fig. S4:**
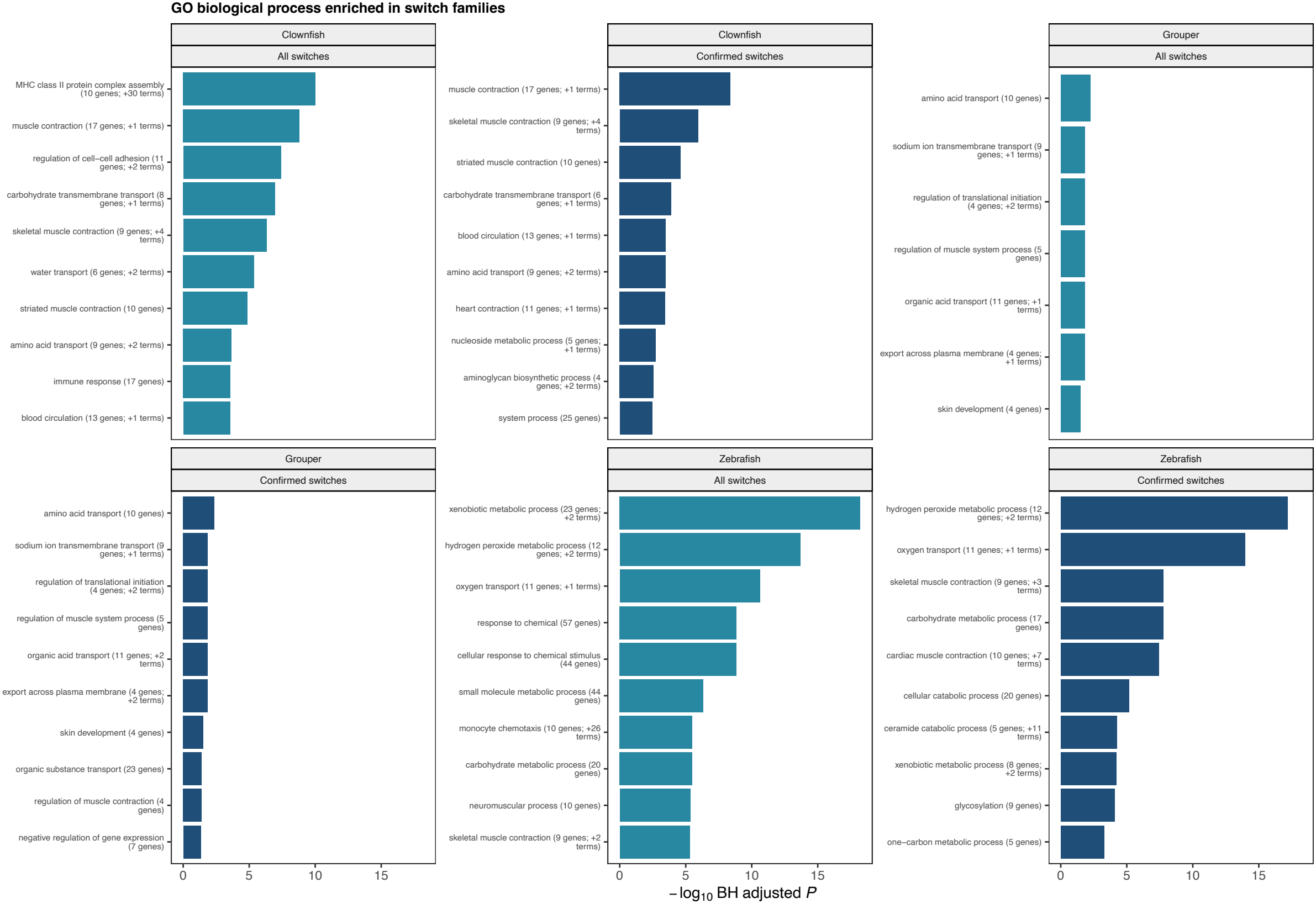
Gene Ontology enrichment of switch families. Biological-process terms enriched among families with at least one switch pair, for all switches and for replicate-confirmed switches, against all families with a pair in that species.

**Fig. S5:**
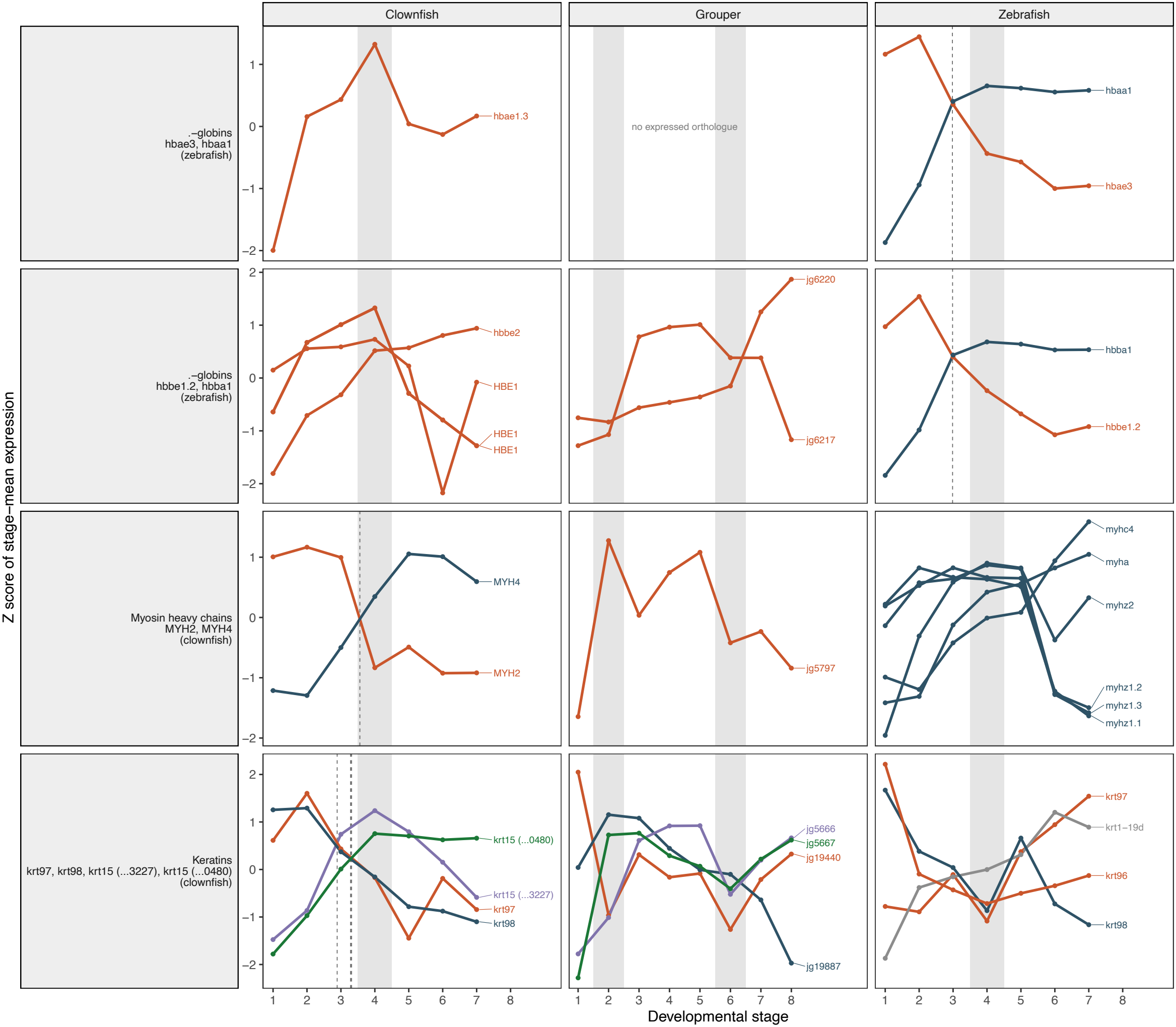
Known developmental switches and their orthologues in the other species. In the species named in each row label, each listed gene has its own colour; in the other two species, each of its Orthofinder pairwise orthologues are drawn in the same colour, and grey marks an orthologue of more than one listed gene. Lines, mean log2 CPM per stage, z-scored across stages for each gene; grey bands, thyroid-hormone, dashed lines, crossings of pairs called switches. The zebrafish globin switch, the myosin heavy chain and keratin switches in clownfish are discussed in the discussion section of the main manuscript.

**Fig. S6:**
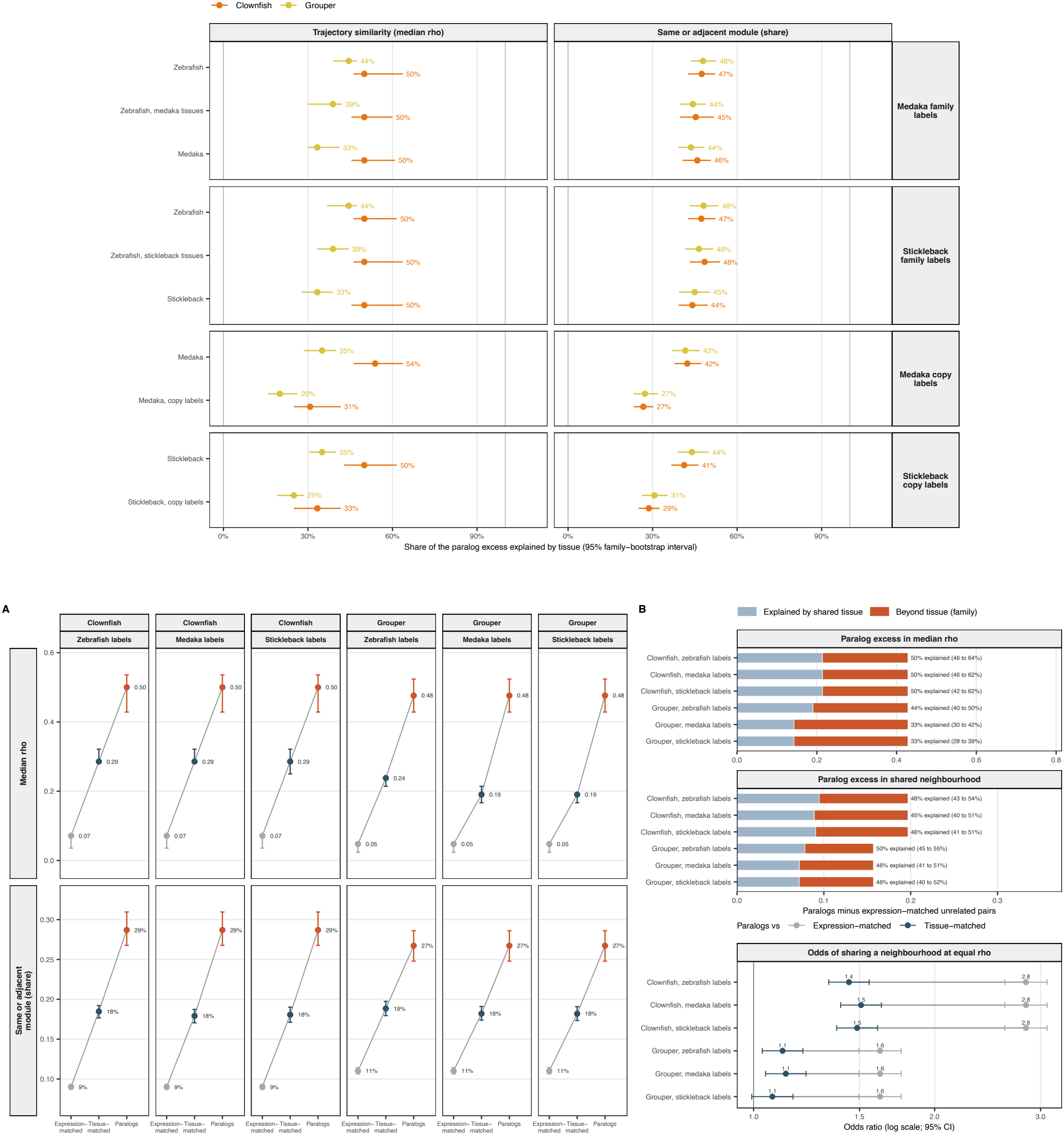
The tissue control gives similar results when tissues come from closer relatives of clownfish and grouper. Here I check how the result of the tissue matched test changes if instead of the matching expression of orthologs to the top Bgee tissue from zebrafish, I match it to the top Bgee tissues from medaka and stickleback, which are both percomorphs and phylogenetically closer to clownfish and grouper. The top panel shows the results. The family labels are an average of all genes within a gene family (orthogroup). The y-axis denotes the paralog excess expalined by using the zebrafish familiy labels (default), using the zebrafish family labels but restricted to only the same set of tissues that are also in medaka (shows partitioning of tissue effects), and lastly using the medaka family labels and its tiusses. The copy label panel shows the results when using the medaka or stickleback ortholog of the clownfish/grouper genes. If there are sevaral orthologs, I take the average. This can allow two copies to get two different tissue labels. Using the percomorph labels the paralog estimates for expression trajectory gets slightly conservative for the grouper, but remains unchanged for cownfish. The network contexts stay roughly unchanged. The lower panles A and B shows the same plots as Fig 4C-D redrawn using the medaka and stickleback labels.

**Fig. S7:**
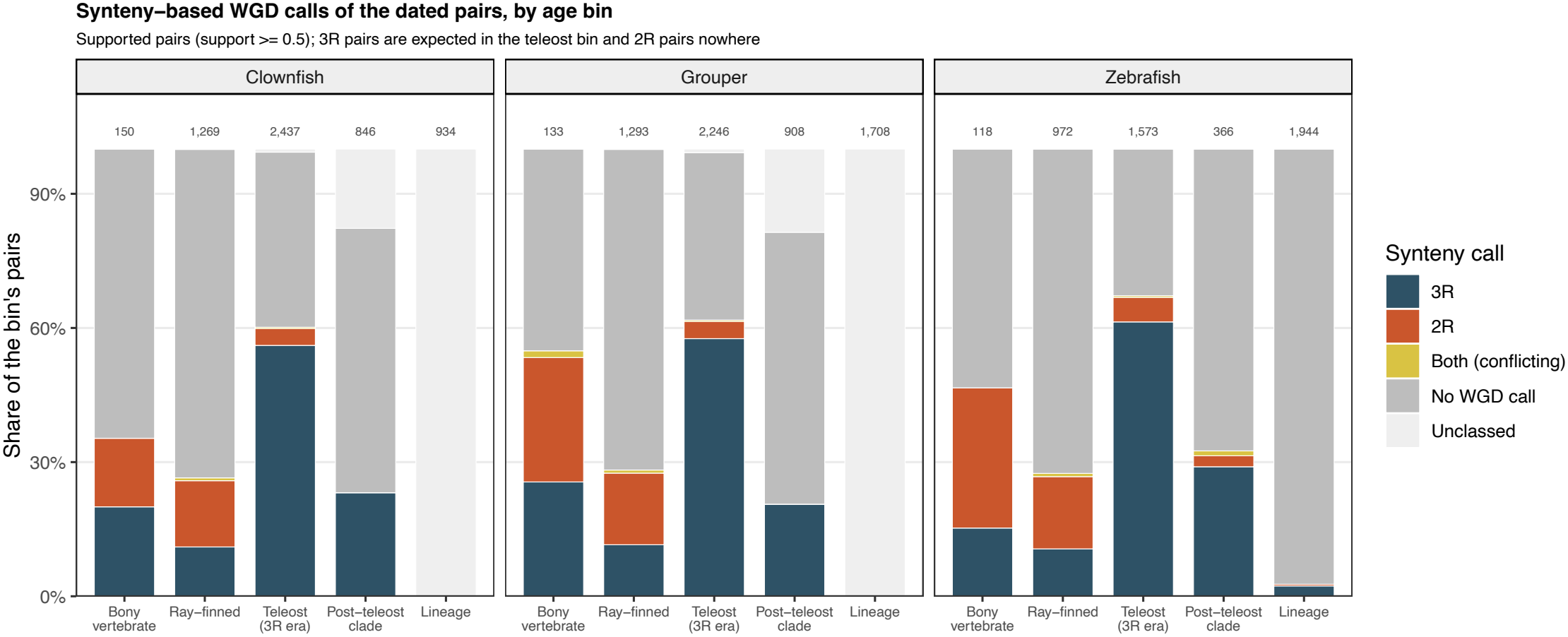
Most synteny-identified 3R ohnologs date to the teleost branch. For each species and age bin, the share of dated pairs (node support ≥ 0.5) by synteny label of their duplication event (3R, 2R, both, no WGD call, unclassified); numbers, pairs per bin. 3R pairs are expected in the teleost bin.

**Fig. S8:**
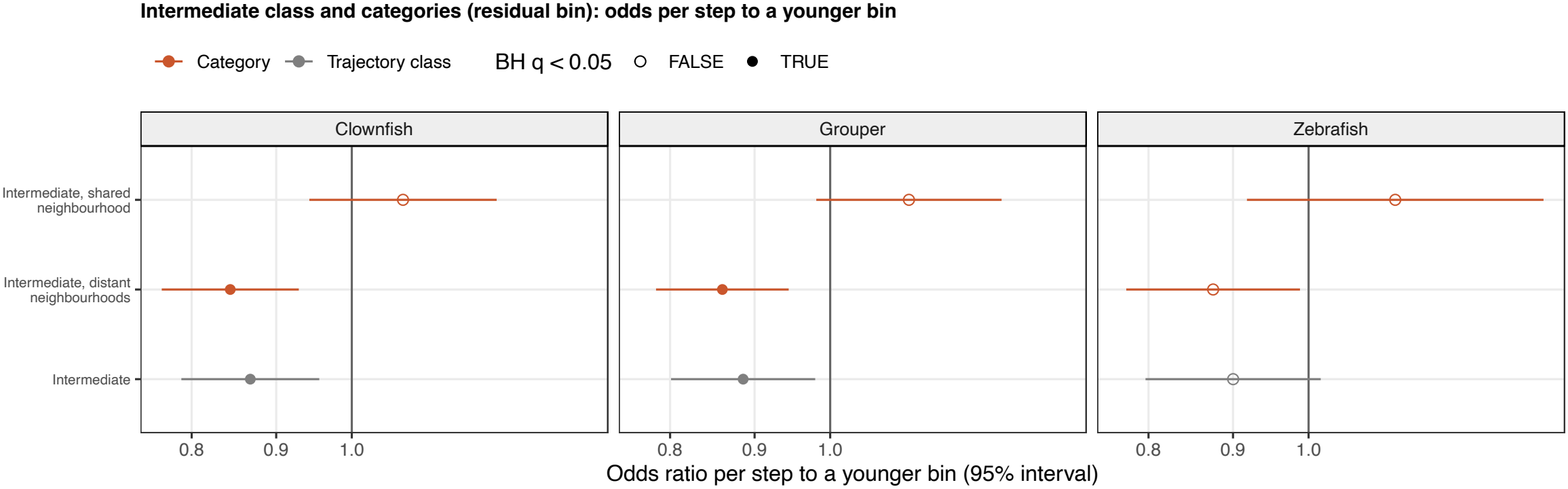
The intermediate class becomes more common among older duplications. Odds ratio per step to a younger age bin for the intermediate trajectory class and the two intermediate categories (shared and distant neighbourhoods), from logistic mixed models with random intercepts for family and duplication event; bars, 95% Wald intervals; filled points, BH q < 0.05.

**Fig. S9:**
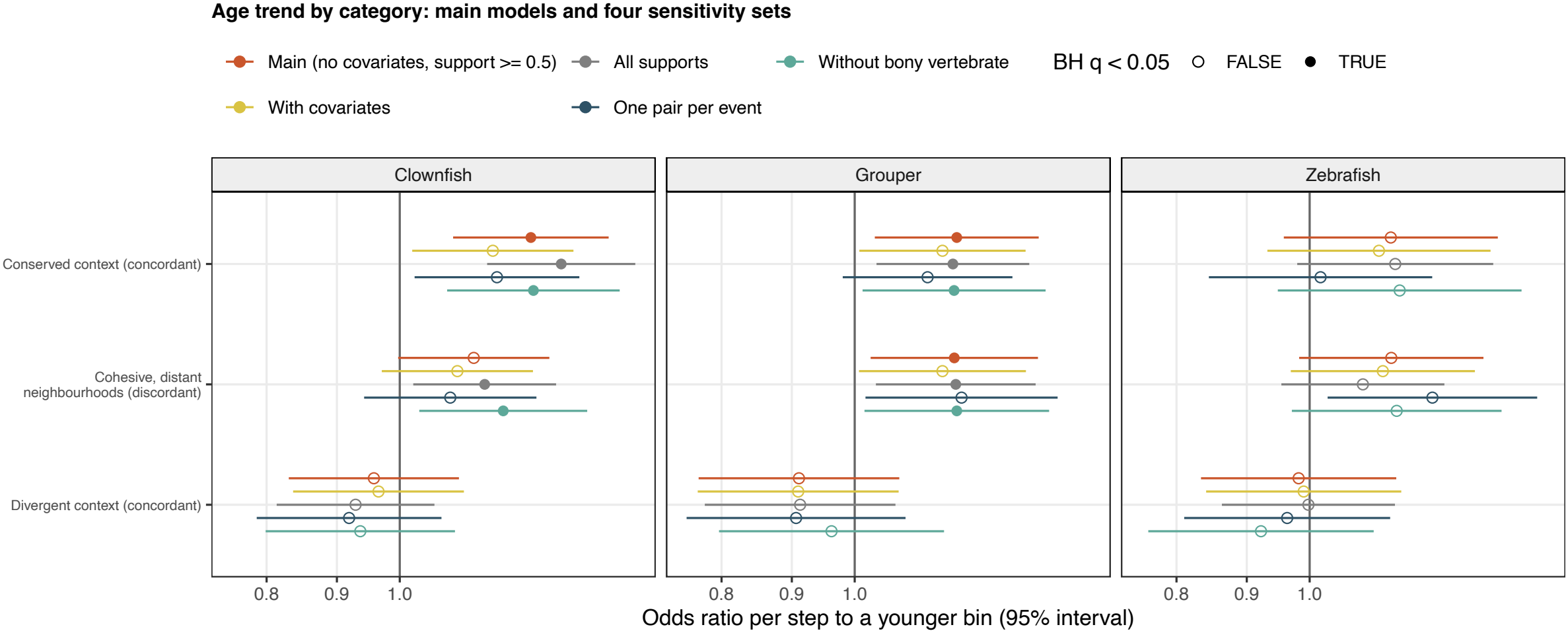
Sensitivity of the age trends. Odds ratio per step to a younger bin for each composite category, from the main models (no covariates, support ≥ 0.5) and four sensitivity sets: with covariates (mean expression, expression difference, minimum amplitude and read ambiguity), all node supports, one random pair per duplication event (family random effect only), and without the bony-vertebrate bin.

**Fig. S10:**
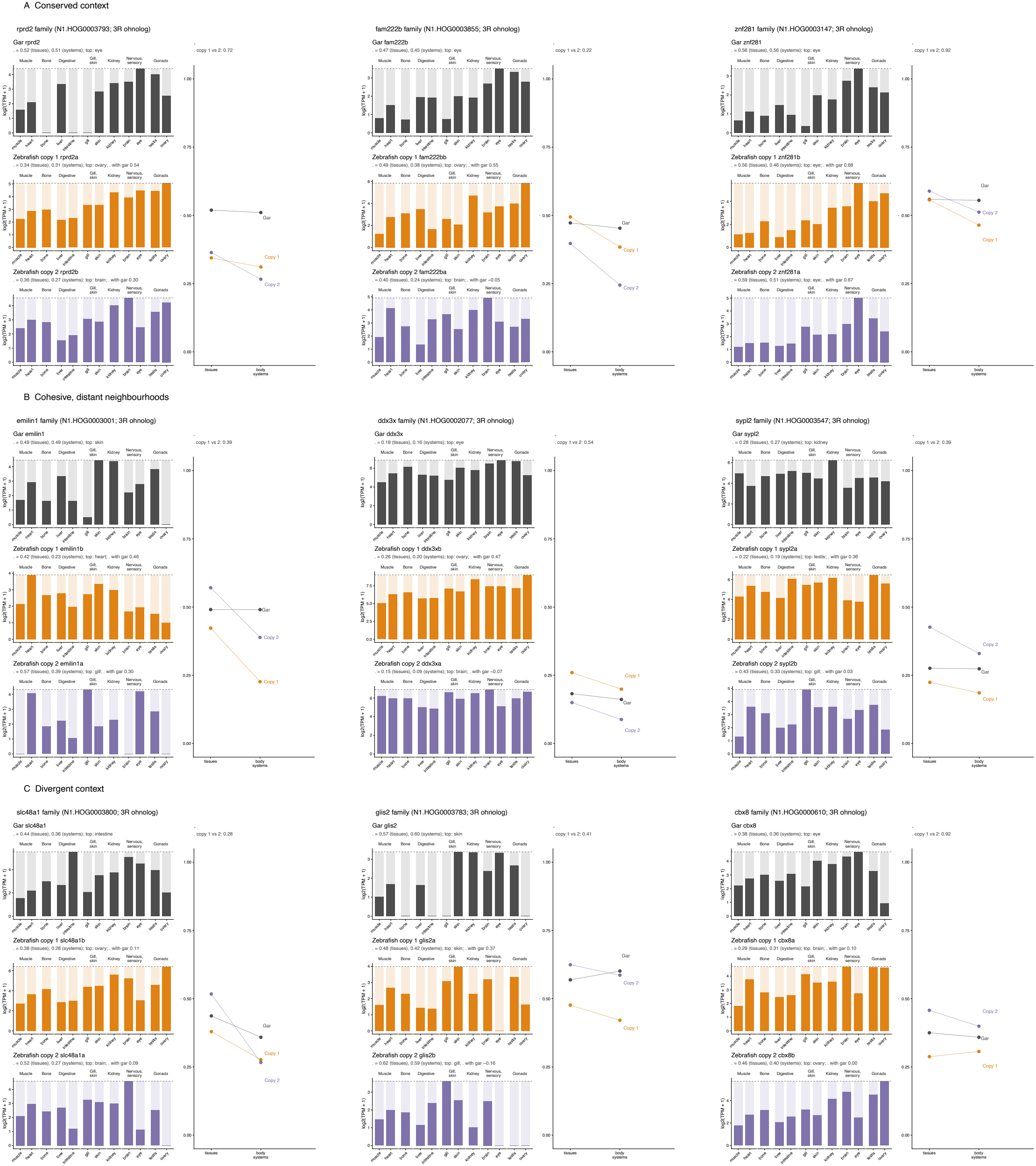
Tissue profiles of example 3R ohnolog families in gar and zebrafish. Three families from each of (A) conserved context, (B) cohesive pairs in distant neighbourhoods and (C) divergent context, each with one gene in spotted gar, which diverged prior to the teleost genome duplication, and two 3R copies in zebrafish (also in clownfish and grouper). The functional category is that of the zebrafish pair. Bars, adult expression (log2(TPM + 1)) of the gar gene (dark grey) and the two zebrafish copies (orange, purple) in the Bgee tissues sampled in both species. The tissue are grouped into body systems; the pale bar and dashed line mark each gene’s highest tissue. Tissue specificity τ is the mean of the pale gaps (1 − x/xmax) over the other tissues. Above each bar plot: τ across tissues and body systems, top tissue and, for the copies, the Spearman correlation (ρ) of their tissue ranking with gar copy. The right panels dot plots shows the three genes’ τ and ρ between the zebrafish copies. Copy 1 is the copy whose ranking agrees more with gar, gar genes are named after their zebrafish orthologues. Families were chosen as those closest to their category’s median change in τ and median τ difference between the copies.

